# Targeting the mitotic checkpoint evokes antitumor innate immune responses in Ewing sarcoma

**DOI:** 10.64898/2026.11.28.769878

**Authors:** Shunya Ohmura, Marcella Mandel, Hitoshi Matsuo, Annika Jeschke, Annika Tietz, Emie Humann, Jing Li, Mallory Brodnik, Endrit Vinca, A. Katharina Ceranski, Martha J. Carreño-Gonzalez, Florian Selt, Romain Sigaud, Eleanor Burgess, Felix Bestvater, Uta Dirksen, Chong Sun, Adelheid Cerwenka, Thomas G. P. Grünewald

**Affiliations:** Division of Translational Pediatric Sarcoma Research, German Cancer Research Center (DKFZ), Heidelberg, Germany; Hopp Children’s Cancer Center Heidelberg (KiTZ), Heidelberg, Germany; National Center for Tumor Diseases (NCT), NCT Heidelberg, a partnership between DKFZ and Heidelberg University Hospital, Heidelberg, Germany; Division Immune Regulation in Cancer, German Cancer Research Center (DKFZ), Heidelberg, Germany; Department of Pediatric Oncology, Hematology, Immunology and Pulmonology, Heidelberg University Hospital, Heidelberg, Germany; Clinical Cooperation Unit Pediatric Oncology, German Cancer Research Center (DKFZ), German Cancer Consortium (DKTK), Heidelberg, Germany; University Hospital Jena, Department of Pediatrics and Adolescent Medicine, Friedrich Schiller University Jena, Jena, Germany; Comprehensive Cancer Center Central Germany (CCCG), Jena, Germany; Department of Immunobiochemistry, Mannheim Institute for Innate Immunoscience (MI3), Medical Faculty Mannheim, Heidelberg University, Mannheim, Germany; Molecular Systems Engineering and Advanced Materials (IMSEAM), Heidelberg University, Heidelberg, Germany; Light Microscopy Core Facility, German Cancer Research Center (DKFZ), Heidelberg, Germany; West German Cancer Center, University Hospital Essen, University of Duisburg-Essen, Essen, Germany; DKFZ-Hector Cancer Institute at the University Medical Center, Mannheim, Germany; European Center for Angioscience (ECAS), Medical Faculty Mannheim, Heidelberg University, Mannheim, Germany; Institute of Pathology, Heidelberg University Hospital, Heidelberg, Germany

**Keywords:** Ewing sarcoma, TTK protein kinase, monopolar spindle 1, MPS1, mitotic checkpoint, spindle assembly checkpoint, natural killer cell, innate immunity, luvixasertib, CFI-402257, targeted therapy, prognostic biomarker

## Abstract

Ewing sarcoma (EwS) is a highly aggressive bone- and soft-tissue-associated malignancy mainly affecting children, adolescents, and young adults. In light of the rapid clinical development of immunotherapies in adulthood cancers, several immunotherapeutic approaches have been clinically investigated in pediatric oncology. However, their therapeutic efficacy was limited mainly due to immunosuppressive tumor microenvironments (TME) where immune effector cells are physically excluded and functionally dysregulated. Therefore, it is essential to develop a novel therapeutic strategy capable of directly targeting and reducing tumor mass to improve tumor-immune cell interaction on the one hand and reactivating immune effector cells to overcome the immunosuppressive TME on the other hand.

Here, by screening potential therapeutic targets using transcriptomes of EwS tumors and a comprehensive normal tissue atlas, clinical datasets of EwS patients, and pharmaceutical database queries, we identified TTK protein kinase (alias MPS1) – a dual-specificity kinase essential for the mitotic checkpoint regulation – as a prominent druggable target. We demonstrate that high TTK expression is significantly correlated with poor patient overall survival in EwS, and that *TTK* silencing or pharmacological TTK inhibition significantly inhibits EwS growth in vitro and in vivo. Our integrative analysis of transcriptomes after genetic and pharmacological TTK inhibition revealed that TTK inhibition induces phenotypes associated with innate immune responses in EwS. Notably, pharmacological TTK inhibition in EwS upregulates natural killer (NK) cell receptor ligands and significantly enhances NK cell-mediated cytotoxicity, underscoring the potential of TTK inhibition to overcome the immunosuppressive TME in EwS.

Collectively, we identify TTK as a new druggable target with a strong prognostic value in EwS. We propose a novel therapeutic strategy to target the mitotic checkpoint in order to reactivate antitumor immune responses in otherwise immunologically silent EwS.

## INTRODUCTION

Ewing sarcoma (EwS) is a highly aggressive bone- and soft-tissue-associated malignancy mainly affecting children, adolescents, and young adults^1^. Genetically, EwS is characterized by chromosomal translocations involving genes of the *FET* family of RNA binding proteins (*FUS*, *EWSR1*, *TAF15*) and various *ETS* transcription factors, generating fusion oncogenes (most commonly *EWSR1::FLI1* and *EWSR1::ERG*)^2–4^. The encoded FET::ETS fusion oncoproteins exhibit neomorphic functions as aberrant transcription and splicing factors which massively rewire the entire transcriptome in the cells of origin, leading to tumorigenesis^1,5,6^.

Due to its aggressiveness with high metastasis and recurrence rates, multimodal therapies consisting of surgery, cytotoxic agents and radiotherapy have been established, with multiagent chemotherapy being essential to eliminate residual EwS cells^7^. By improving chemotherapy regimens, particularly through interval intensification, the overall survival of patients with localized disease has reached up to ∼75%^8–10^. However, the outcome of patients with metastatic or recurrent disease remains less than ∼30%^7–9^. Furthermore, the current chemotherapy regimens including topoisomerase inhibitors, alkylating agents and vinca alkaloids as well as radiation therapy are associated with short- and long-term sequelae and responsible for secondary malignancies^7,11,12^. Therefore, the development of more effective therapies with a better safety profile is mandatory to minimize the toxicity.

In light of the rapid progress of immunotherapy in adulthood cancers, immunotherapies have also been clinically investigated in pediatric cancers and some of them have been successfully implemented, such as GD2-targeted monoclonal antibodies for high-risk neuroblastoma^13^, CD19 chimeric antigen receptor (CAR) T cell therapy for therapy-refractory leukemia/lymphoma^14^, and recently melanoma-associated antigen 4 (MAGEA4)-directed TCR therapy for synovial sarcoma^15^. Although several immunotherapeutic approaches have been clinically investigated also in EwS, none of them has demonstrated expected efficacy so far^16,17^. Recent studies characterizing the immune landscape of EwS demonstrated immunosuppressive tumor microenvironments (TME) where immune effector cells are not only physically excluded but also functionally dysregulated by various cellular, secretory and physical factors, preventing effective tumor cell killing^17–20^. Therefore, the discovery of therapeutic targets of which inhibition reduces tumor mass and simultaneously reactivates immune effector cells (treatment-induced antitumor immune responses) are desirable to improve immunotherapies^21^.

In this study, we sought to identify potential therapeutic targets using a multi-layered target screening approach on grounds of following criteria: 1) Overexpression in EwS compared to normal tissues to minimize potential adverse effects. 2) Negative association of target overexpression with patient survival to identify high risk patients who could benefit from the targeted therapy. 3) Availability of highly specific drugs with a clinical grade in order to promptly translate our findings. Using this extended approach, we identified Tat-associated CTD kinase derived from mitogenically stimulated human primary T lymphocytes (TTK) protein kinase (alias Monopolar Spindle 1, MPS1) – a dual-specificity kinase essential for the mitotic checkpoint (also called spindle assembly checkpoint, SAC) regulation^22–26^. It should be noted that TTK has been cited mistakenly as ‘Threonine Tyrosine Kinase’, probably due to its uncertain acronymization in the initial descriptions^22,27–29^. Molecularly, TTK plays an essential role in initiating the mitotic checkpoint: TTK creates an assembly scaffold for the mitotic checkpoint complex (MCC) by phosphorylating scaffold kinetochore scaffold 1 (KNL1) on kinetochores which remain unattached by mitotic spindles^30,31^. Further phosphorylation of mitotic arrest deficient 1 like 1 (MAD1L1) and BUB1 mitotic checkpoint serine/threonine kinase (BUB1) by TTK facilitates the assembly of the MCC^26,32–35^ which eventually allosterically inhibits anaphase-promoting complex (APC/C) activity^35,36^, leading to mitotic arrest^37–39^. Thus, TTK contributes to securing chromosomal alignment prior to transitioning into anaphase, thereby ensuring proper chromosomal segregation^37–39^.

In this study, by combining well-curated clinical datasets of EwS patients, transcriptomes of EwS and comprehensive normal tissues, genetic and pharmacological TTK inhibition, transcriptome profiling post TTK inhibition, and in vitro and in vivo functional analyses, we demonstrate that TTK is a promising novel druggable target with a strong prognostic value in EwS. TTK inhibition not only reduces EwS growth but also induces phenotypes stimulating innate immune responses, thereby sensitizing EwS cells to NK cell-mediated cytotoxicity. Thus, our findings may open up new avenues to reactivate antitumor immune responses in otherwise immunologically silent tumors.

## RESULTS

### Stepwise target filtering reveals TTK as a potential therapeutic target in EwS

To identify new therapeutic targets for EwS, we interrogated our previously published well-curated transcriptome dataset comprising 50 primary EwS and 929 normal tissue samples derived from 71 tissue entities^40^. First, we screened for genes highly differentially expressed in EwS compared to normal tissues using a log_2_ cut-off value of 1.5-fold (**Fig. 1a,b, Suppl. Table 1**), filtering out 19,729 genes out of 20,363 total genes (634 hits). Second, using our EwS patient cohort for which paired transcriptomes and survival data were available (*n*=166) covering 608 of the 634 overexpressed genes (96%), we further restricted genes of which overexpression confers prognostically negative values (186 hits). Bonferroni adjustment of *P*-values for multiple comparisons further narrowed down the list to 37 remaining hits (all *P_adj_*<0.05) (**Fig. 1a, Suppl. Table 2**). Third, to facilitate prompt clinical translation of our findings, we queried pharmacological databases (DrugBank, ChEMBL, PubChem, ClinicalTrials.gov) whether for the 37 hits there are specific inhibitors with a clinical grade available (**Fig. 1c,d**). Using this pipeline, we identified two prominent druggable targets, TTK protein kinase (TTK) and ribonucleotide reductase regulatory subunit M2 (RRM2). In our previous study, we reported that high RRM2 expression confers aggressive phenotype to EwS being frequently associated with metastasis, and that targeting RRM2 overcomes chemoresistance in EwS^41^.

**Fig. 1.**
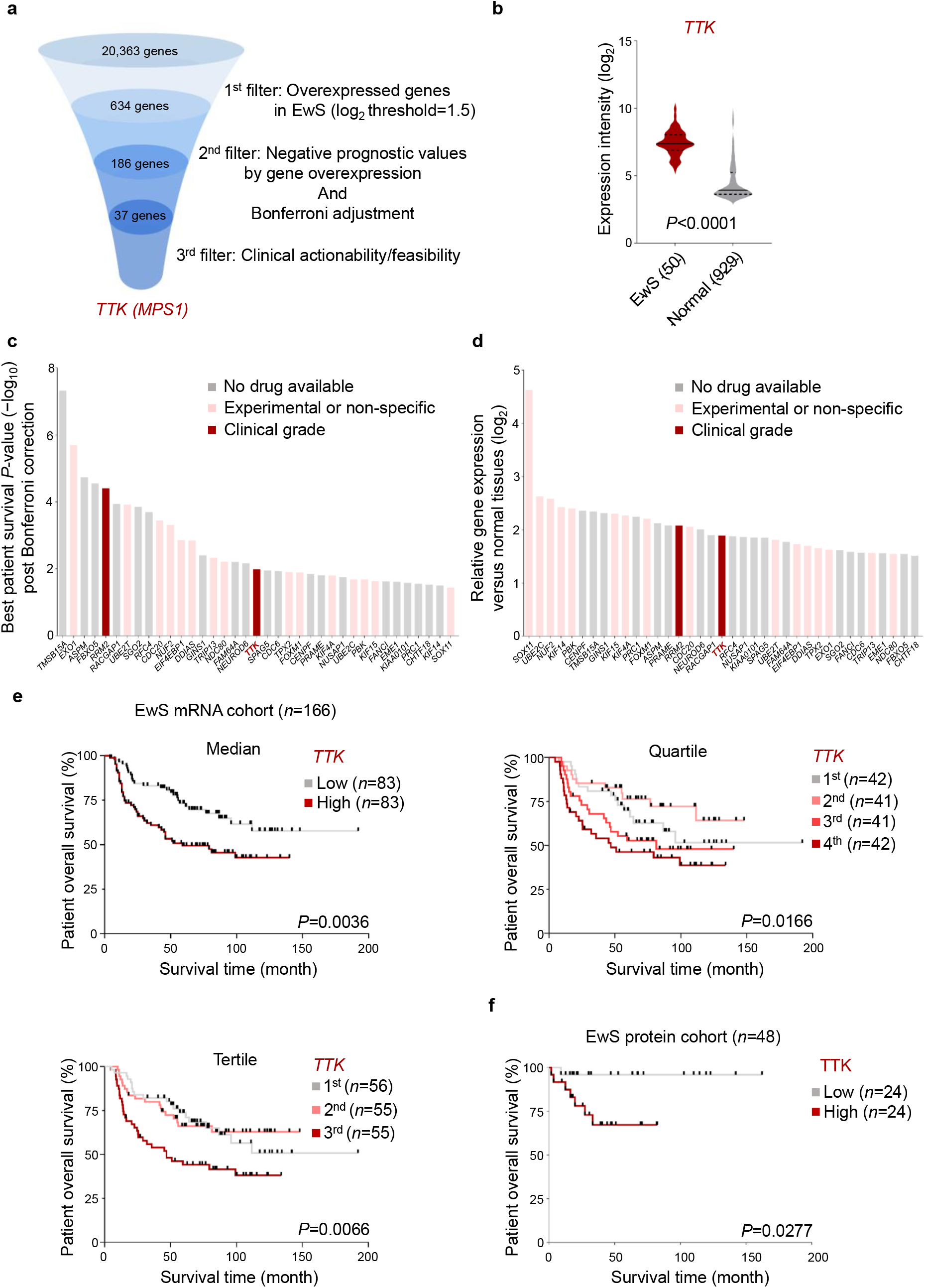
Stepwise target filtering reveals TTK as a potential therapeutic target in EwS. **a)** Schematic illustration for the stepwise target filtering process to identify potential therapeutic targets. **b)** Violin plot for *TTK* expression analysis in 50 EwS and 929 normal tissues. Horizontal lines indicate median and striped lines indicate quartiles. TTK expression levels between two groups were compared using a Welch’s unpaired t-test. **c)** Analysis of patient survival relevance by target gene overexpression. Data are presented as Bonferroni-corrected best *P*-values (−log_10_) of patient survival probability calculated by an optimal cut-off expression value for each gene filtrated by the target identification process in 166 EwS patient cohort. Grey color indicates targets for which no drugs were available, light red color indicates targets for which experimental or non-specific drugs were available, and red color indicates targets for which specific and clinical grade drugs were available. **d)** Relative log_2_ gene expression levels of genes filtrated by the target identification process in 50 EwS tumor samples normalized to average expression values of 929 normal tissue samples. Grey color indicates targets for which no drugs were available, light red color indicates targets for which experimental or non-specific drugs were available, and red color indicates targets for which specific and clinical grade drugs were available. **e)** Kaplan-Meier survival analyses stratified by *TTK* expression of 166 EwS tumors by median, tertile, and quartile. Survival functions were compared using a log-rank test. **f)** Kaplan-Meier survival analysis stratified by median TTK protein expression of 48 independent primary EwS tumors. Survival functions were compared using a log-rank test.

To corroborate our screening results on the negative prognostic value of TTK in terms of patient outcome, we analyzed potential correlations of *TTK* expression levels and patient overall survival by stratifying *TTK* expression levels in median, tertile and quartile, showing a significant worse patient overall survival (*P*=0.0036, 0.0066, 0.0166, respectively) depending on *TTK* mRNA expression levels (**Fig. 1e**). Analysis of a recently published proteome dataset with corresponding clinical data of 48 primary EwS tumor samples^42^ confirmed that high TTK protein expression is significantly associated with worse patient survival (*P*=0.0277) (**Fig. 1f**).

To gain a first insight into the biological roles of TTK in EwS, we further analyzed *TTK* co-expressed genes using the transcriptome data from the EwS cohort mentioned above (*n*=166) by calculating *Pearson* correlation coefficients (|r*_Pearson_*| >0.5) and performed gene ontology (GO) enrichment analysis of these genes co-expressed with *TTK*, revealing connections to cell cycle and cell division, particularly mitotic cell cycle (**Suppl. Fig. 1, Suppl. Table 3**), while we did not observe significant GO enrichment for inversely expressed genes with *TTK* (**Suppl. Table 4**), suggesting that TTK plays an important role in regulating mitosis in EwS tumors. In sum, our results revealed that TTK is highly overexpressed in EwS tumors and associated with proliferative signatures and worse patient survival.

### *TTK* silencing impairs EwS growth in vitro and in vivo

To test the potential of TTK as a therapeutic target, we first examined whether *TTK* is differentially highly expressed in EwS cell lines versus non-neoplastic cells by comparing *TTK* expression levels in six established EwS cell lines and mesenchymal stem cells originally derived from EwS patients. As shown in **Fig. 2a**, *TTK* is indeed overexpressed in EwS. Next, we engineered three EwS cell lines (A-673, ES7, TC-71) to conditionally express doxycycline (Dox)-inducible shRNAs against *TTK* or a non-targeting control shRNA (Tet-pLKO all-in-one vector system) by lentiviral transduction, achieving 10–25% residual *TTK* expression after Dox treatment (**Suppl. Fig. 2a**). As a first functional analysis, we performed proliferation assays after *TTK* silencing by counting viable and dead cells using trypan blue dye exclusion method, showing a strong reduction of viable cells (∼50–90%) in the three EwS cell lines (**Fig. 2b,c**). We also observed an increase in cell death, especially EwS cells with strong *TTK* silencing (∼20% residual *TTK* expression) (**Fig. 2c, Suppl. Fig. 2a**). To evaluate long-term effects of *TTK* silencing, we assessed clonogenic growth over around ten days by sustained *TTK* silencing, demonstrating a significant reduction of colony area/intensity in the three EwS cell lines (**Fig. 2d**). To further consolidate the therapeutic potential of TTK by using in vivo models, we performed conditional *TTK* silencing experiments using immunocompromised NOD/SCID/gamma (NSG) mice. To this end, we subcutaneously engrafted either A-673 or TC-71 EwS cells and induced either non-targeting shRNA or two different shRNA against *TTK* over 9–20 days, depending on the cell line models. In line with our in vitro findings, *TTK* silencing significantly impaired tumor growth of both xenografted EwS cell lines, while induction of non-targeting shRNA did not influence EwS growth (**Fig. 2e,f**). We confirmed clear reduction of TTK protein levels by *TTK* silencing using immunohistochemistry (IHC) (**Fig. 2g, Suppl. Fig. 2b**). The observed tumor growth reduction was accompanied by strong decrease of mitotic cells (∼50–90%) (**Fig. 2h**). Unexpectedly, we observed significant reduction of apoptotic cells assessed by IHC for cleaved caspase 3 after *TTK* silencing (**Fig. 2i**), which may link to one of the potential mechanisms underlying therapy resistance of sustained TTK inhibition.

**Fig. 2.**
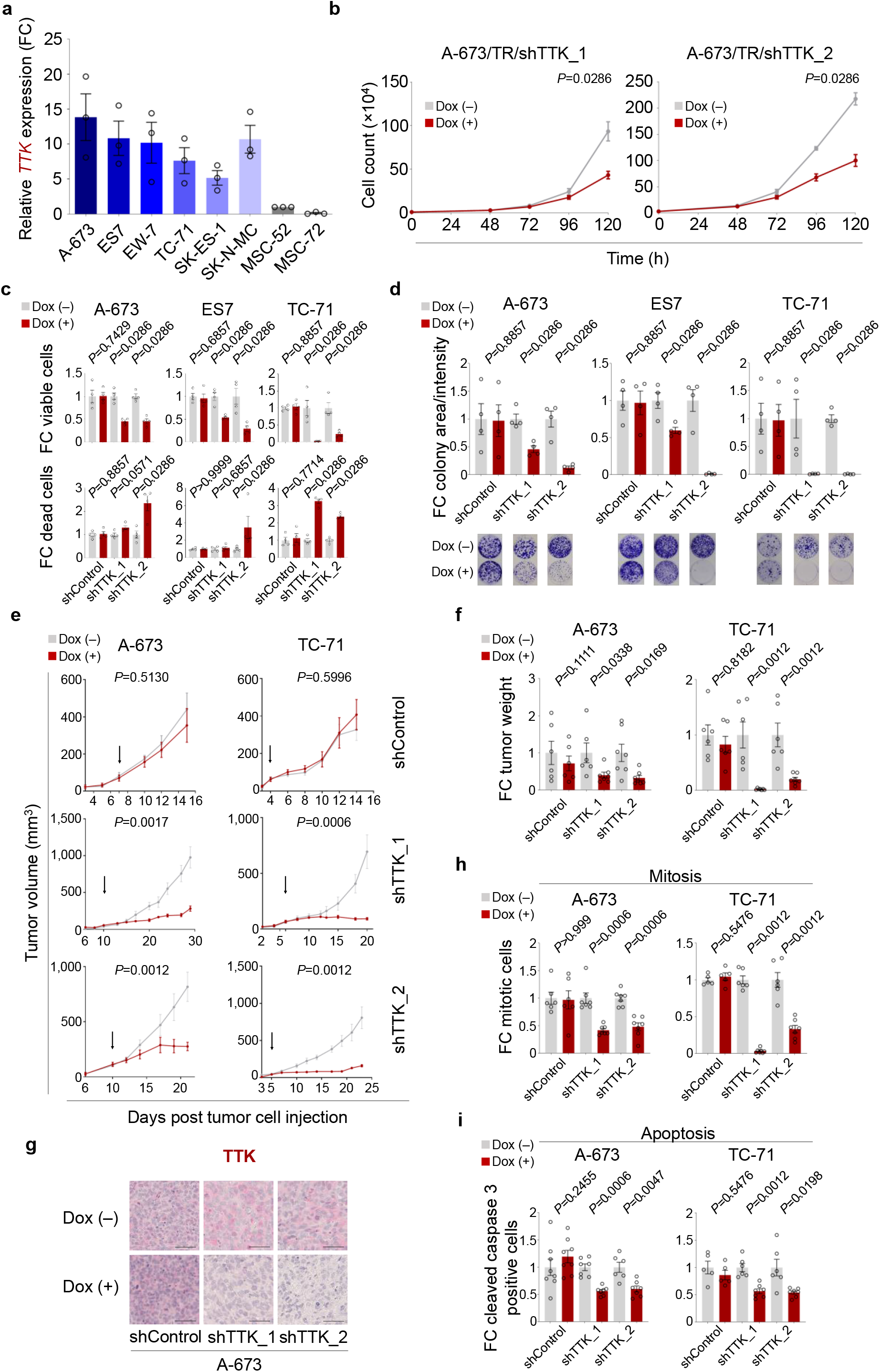
TTK silencing impairs EwS growth in vitro and in vivo. **a)** *TTK* expression analysis in six EwS cell lines (A-673, ES7, EW-7, TC-71, SK-ES-1 and SK-N-MC) and two patient-derived mesenchymal stem cells (MSC-52 and MSC-72). Expression values were normalized to that of MSC-52. Horizontal bars indicate means and whiskers indicate the SEM. *n*=3 biologically independent experiments. **b)** Proliferation analyses at 48 h, 72 h, 96 h and 120 h after *TTK* silencing in A-673 EwS cells with two different shRNAs against *TTK*. Viable cells were counted by trypan blue exclusion using an automated cell counter. Horizontal bars indicate means and whiskers indicate the SEM. Differences between two conditions (Dox– vs Dox+) at 120 h after *TTK* silencing were compared using a two-sided Mann-Whitney *U* test. *n*=4 biologically independent experiments. **c)** Cell viability analyses at 96 h (TC-71) and at 120 h (A-673 and ES7) after induction of either non-targeting shControl or *TTK* silencing with two different shRNAs against *TTK* in three EwS cell lines. Viable and dead cells were counted by trypan blue exclusion using an automated cell counter and values were normalized to Dox– for each shRNA. Horizontal bars indicate means and whiskers indicate the SEM. Differences between two conditions (Dox– vs Dox+) for each shRNA were compared using a two-sided Mann-Whitney *U* test. *n*=4 biologically independent experiments. **d)** Clonogenic growth analyses after induction of either non-targeting shControl or *TTK* silencing with two different shRNAs against *TTK* for 9–11 d in three EwS cell lines. Colonies were stained with crystal violet, and colony area and intensity were analyzed with ImageJ Plugin ColonyArea. Data are shown as fold change (FC) by normalizing to Dox– for each shRNA. Horizontal bars indicate means and whiskers indicate the SEM. Differences between two conditions (Do – vs Dox+) for each shRNA were compared using a two-sided Mann-Whitney *U* test. *n*=4 biologically independent experiments. **e)** Tumor growth analyses of subcutaneously xenografted A-673 and TC-71 EwS cells after induction of either non-targeting shControl or *TTK* silencing with two different shRNAs against *TTK*. Each shRNA was induced at the days indicated by arrows. Data are shown as mean tumor volumes with whiskers indicating the SEM. Tumor volume differences between two conditions (Dox– vs Dox+) for each shRNA were compared using a two-sided Mann-Whitney *U* test. *n*=6–7 for each group (Dox– vs Dox+). **f)** Analyses of tumor weight of xenografted A-673 and TC-71 EwS cells at the experiment end. Data are shown as fold change (FC) by normalizing to Dox– for each shRNA. Horizontal bars indicate means and whiskers indicate the SEM. Tumor weight differences between two conditions (Dox– vs Dox+) for each shRNA were compared using a two-sided Mann-Whitney *U* test. *n*=6–7 for each group (Dox– vs Dox+). **g)** Immunohistochemical analyses for TTK silencing confirmation in A-673 xenografts. Scale bar=50 µm. **h)** Histological analyses of mitotic counts in A-673 and TC-7 xenografts at the experiment end. Data are shown as fold change (FC) by normalizing to Dox– for each shRNA. Horizontal bars indicate means and whiskers indicate the SEM. Differences between two conditions (Dox– vs Dox+) for each shRNA were compared using a two-sided Mann-Whitney U test. *n*=5–7 for each group (Dox– vs Dox+). **i)** Immunohistochemical analyses of apoptotic cells using cleaved caspase 3 staining in A-673 and TC-71 xenografts at the experiment end. Data are shown as fold change (FC) by normalizing to Dox– for each shRNA. Horizontal bars indicate means and whiskers indicate the SEM. Differences between two conditions (Dox– vs Dox+) for each shRNA were compared using a two-sided Mann-Whitney U test. *n*=5–7 for each group (Dox– vs Dox+).

Collectively, *TTK* silencing significantly reduces EwS proliferation and growth mainly by decreasing mitotic cells in vitro and in vivo.

### Pharmacological TTK inhibition impairs EwS growth in vitro and in vivo

To further evaluate the therapeutic potential of TTK inhibition, we sought to inhibit TTK pharmacologically. To this end, we first used the TTK inhibitor MPS1-IN-3^43^ and profiled drug sensitivity in EwS cell lines and additionally in osteosarcoma (OS) cell lines and patient-derived mesenchymal stem cells as control cells. In resazurin-based drug-response assays, we observed selective antitumor effects in EwS cell lines compared to OS cell lines (Mean IC_50_: 0.95 µM vs 3.2 µM), while the cell viability of patient-derived mesenchymal stem cells was reduced only in high concentrations (IC_50_ > 40 µM) (**Suppl. Fig. 3a**), suggesting a potential therapeutic window of TTK inhibition. To validate these results with a more specific TTK inhibitor, we used luvixasertib (CFI-402257)^44–46^ and repeated dose-response assays, demonstrating a higher potency for luvixasertib at lower nanomolar ranges compared to MPS-1-IN-3 (**Fig. 3a**). To confirm target specificity of luvixasertib, we correlated luvixasertib IC_50_ values with *TTK* expression levels of eight EwS cell lines. As shown in **Fig. 3b**, the IC_50_ values of luvixasertib were positively and significantly correlated with the *TTK* expression levels (r*_Pearson_*=0.7604, *P*=0.0285), supporting specific TTK targeting by luvixasertib. In line with the findings observed by *TTK* silencing, pharmacological TTK inhibition with luvixasertib strongly reduced clonogenic growth of four EwS cell lines (A-673, ES7, EW-7, and TC-71) in a dose-dependent manner (50 nM and 100 nM) (**Fig. 3c**). To further verify the antitumor efficacy of luvixasertib in vivo, we subcutaneously xenografted A-673 cells in NSG mice. Once tumors became palpable (∼5 mm in average diameter), animals were randomized into either the treatment (8.5 mg/kg luvixasertib p.o., q.d.) or the control group (DMSO alone). Luvixasertib treatment over nine days significantly slowed down tumor growth compared to the control group (∼60% tumor volume reduction, *P*=0.0145) (**Fig. 3d**) without any overt toxicity (**Suppl. Fig. 3b**). Collectively, these results demonstrate that TTK is a promising druggable target in EwS.

**Fig. 3.**
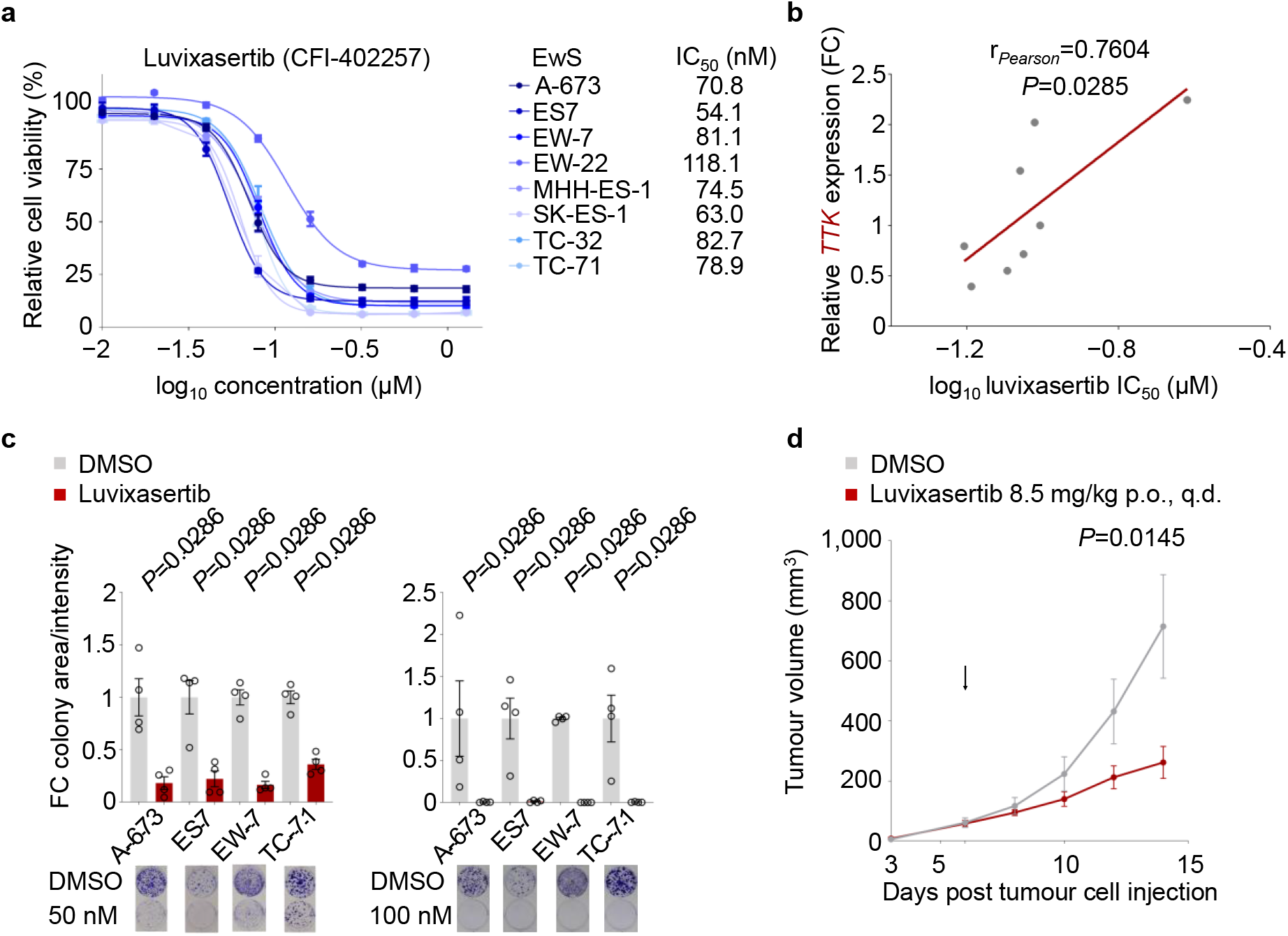
Pharmacological TTK inhibition impairs EwS growth in vitro and in vivo. **a)** Dose response analysis of luvixasertib in eight EwS cell lines (A-673, ES7, EW-7, EW-22, MHH-ES-1, SK-ES-1, TC-32 and TC-71). IC_50_ values were estimated with a non-linear regression curve fit method. *n*=4 biologically independent experiments. **b)** Pearson correlation analysis for *TTK* expression and luvixasertib IC_50_ values. *TTK* expression levels were normalized to that of A-673. Magnitude of the correlation is indicated by Pearson correlation coefficient. **c)** Clonogenic growth analyses after treatment with either vehicle (DMSO), 50 nM luvixasertib or 100 nM luvixasertib for 11 d in four EwS cell lines (A-673, ES7, EW-7 and TC-71). Colonies were stained with crystal violet, and colony area and intensity were analyzed with ImageJ Plugin ColonyArea. Values were normalized to the control vehicle group. Horizontal bars indicate means and whiskers indicate the SEM. Differences between two conditions (vehicle vs luvixasertib) were compared using a two-sided Mann-Whitney *U* test. *n*=4 biologically independent experiments. **d)** Tumor growth analyses of subcutaneously xenografted A-673 EwS cells for pharmacological TTK inhibition with luvixasertib. Once xenografts were palpable, animals were divided into either control group (DMSO) or treatment group (luvixasertib 8.5 mg/kg, p.o., q.d.). Treatment was started at the day indicated by arrow over nine days. Data are shown as mean tumor volumes with whiskers indicating the SEM. Tumor volume differences between two conditions (vehicle vs luvixasertib) were compared using a two-sided Mann-Whitney *U* test. *n*=8 for each group.

### Pharmacological TTK inhibition induces signatures associated with innate immune responses and enhances NK cell-mediated cytotoxicity in EwS

Since a specific kinase inhibitor is prone to therapy resistance, we sought to investigate phenotypes induced by TTK inhibition in order to design a rational drug combination. To this end, we integrated gene expression profiling of A-673 and ES7 after *TTK* silencing and pharmacological TTK inhibition by luvixasertib to mitigate potential unspecific events by genetic or pharmacological TTK inhibition and cell line-dependent effects (**Suppl. Table 5**). Notably, GO enrichment analysis of 94 commonly up- and down-regulated genes using biological process (BP) linked to numerous cellular responses, such as to cytokines including interleukin-1 and various stimuli including toxins and lipopolysaccharide (**Fig. 4a**). Because previous studies have reported on a potential link of mitotic checkpoint inhibition to senescence induction^47,48^, we tested whether luvixasertib may increase β-galactosidase in EwS. As shown in **Suppl. Fig. 4**, we did not observe positive staining indicative of increased β-galactosidase in A-673 and ES7 after luvixasertib treatment, while our Dox-inducible senescence model (DKFZ-BT66)^49^ did, suggesting luvixasertib does not induce classical senescence phenotypes in EwS. Next, to examine the clinical relevance of active innate immunity in EwS, we analyzed a potential prognostic role of innate immunity in EwS using the ‘antiviral innate immune response’ signature. We stratified patients of the mRNA cohort used above (n=166) with a median signature value (high/low), which revealed a significantly better overall survival for the high signature group (*P*=0.0091, hazard ratio=0.5395, 95% confidential interval=0.3376–0.8621) (**Fig. 4b**), suggesting a clinically active role of the innate immune system in EwS.

**Fig. 4.**
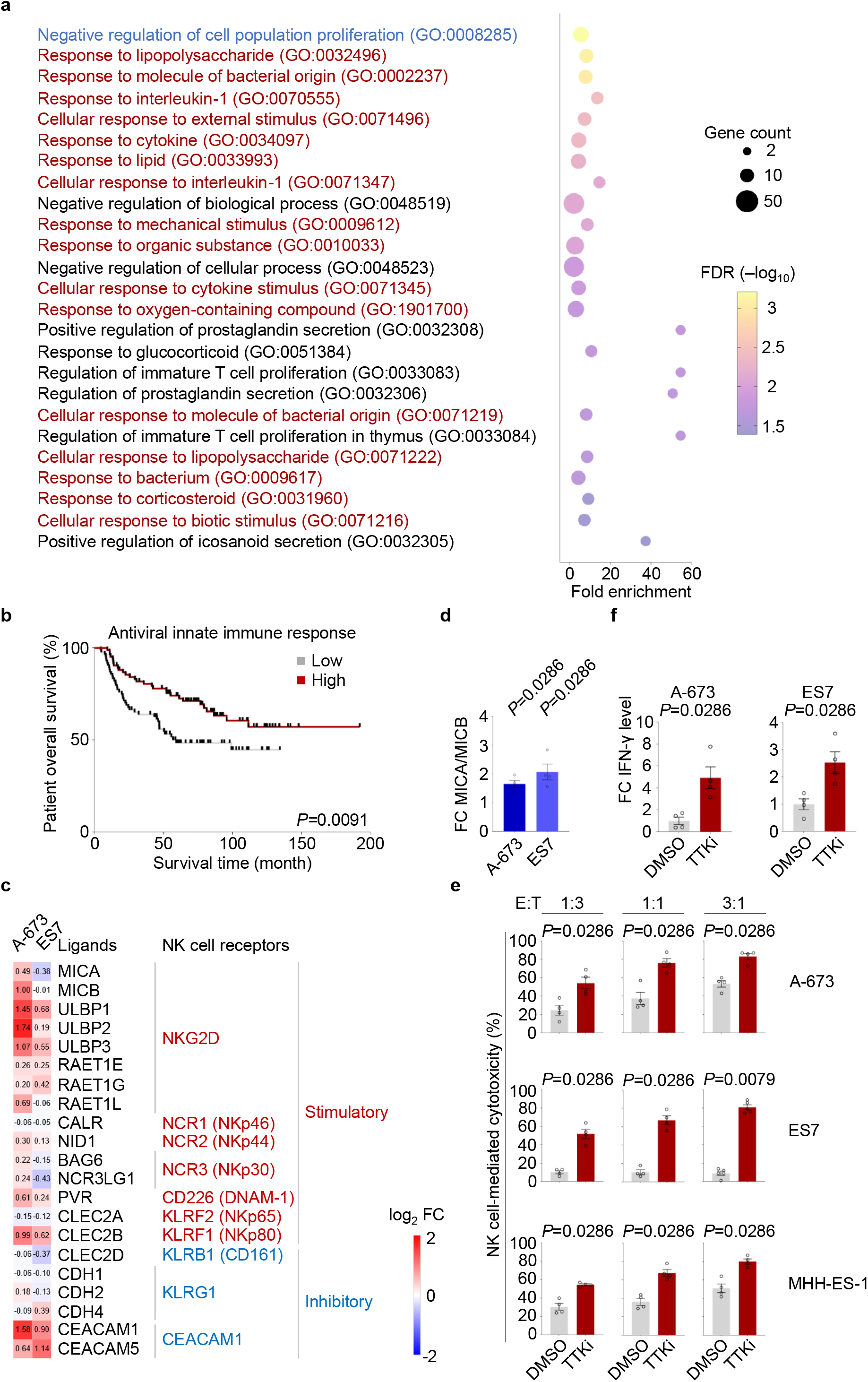
Pharmacological TTK inhibition induces signatures associated with innate immune responses and enhances NK cell-mediated cytotoxicity in EwS. **a)** Bubble plot for overrepresentation analysis of integrated transcriptomes in A-673 and ES7 EwS cells after *TTK* silencing and pharmacological TTK inhibition by luvixasertib using Gene Ontology (GO) enrichment analysis. GO terms in biological process (BP) associated with cellular response to various stimuli and cell proliferation are highlighted in red and blue, respectively. **b)** Kaplan-Meier survival analysis in 166 EwS patients using antiviral innate immune response signature. Patients were stratified by a median signature value and survival functions were compared using a log-rank test. **c)** Transcriptional changes of NK cell receptor ligands after luvixasertib treatment in A-673 and ES7 EwS cells. log_2_ fold change was calculated by comparing mRNA levels of luvixasertib group with vehicle (DMSO) group. **d)** MICA/MICB protein level changes after luvixasertib treatment in A-673 and ES7 EwS cells. Fold change was calculated by comparing MICA/MICB protein levels assessed by flow cytometry in luvixasertib group with vehicle (DMSO) group. Horizontal bars indicate means and whiskers indicate the SEM. Differences between two conditions (DMSO vs luvixasertib) were compared using a two-sided Mann-Whitney U test. *n*=4 biologically independent experiments. **e)** Analysis of NK cell-mediated cytotoxicity in three EwS cell lines (A-673, ES7 and MHH-ES-1). EwS cells were pretreated with either vehicle (DMSO) or luvixasertrib for three days. After drug washout, EwS cells were cocultured with NK-92 in indicated effector:target (E:T) ratios. After 24 h, NK-92 cells were removed and cell viability of remaining EwS cells were assessed by resazurin cell viability assays. Horizontal bars indicate means and whiskers indicate the SEM. Differences between two conditions (DMSO vs luvixasertib) were compared using a two-sided Mann-Whitney U test. At least *n*=4 biologically independent experiments. **f)** IFN-γ level changes after coculture of NK-92 with two EwS cell lines (A.673 and ES7) pretreated with either vehicle (DMSO) or luvixasertib as described in **e**. Fold change was calculated by comparing IFN-γ levels in luvixasertib with vehicle (DMSO) group assessed by Lumit Immunoassay. Horizontal bars indicate means and whiskers indicate the SEM. Differences between two conditions (DMSO vs luvixasertib) were compared using a two-sided Mann-Whitney U test. *n*=4 biologically independent experiments.

Among innate immune effector cells, natural killer (NK) cells play a pivotal role to control tumor growth^50,51^. We therefore investigated whether luvixasertib will modulate NK cell receptor ligand expression by interrogating our transcriptome data of A-673 and ES7 after luvixasertib treatment. Interestingly, we observed transcriptional upregulation of both stimulatory and inhibitory NK cell receptor ligands, particularly in A-673 (**Fig. 4c**). To consolidate this finding, we assessed the expression of major NK cell receptor ligands, MHC class I polypeptide-related sequence A (MICA) and MHC class I polypeptide-related sequence B (MICB), after luvixasertib treatment by flow cytometry. Remarkably, we observed elevated MICA/MICB levels not only in A-673 and but also in ES7 (**Fig. 4d**), suggesting that MICA/MICB expression can be regulated at both the mRNA and protein level by TTK inhibition.

Based on these observations, we hypothesized that luvixasertib induces phenotypes activating the innate immune system in EwS. To test this hypothesis, we pretreated EwS cells (A-673, ES7 and MHH-ES-1) with either luvixasertib or vehicle (DMSO) and, followed by drug washout, cocultured with the human NK cell line NK-92 for 24 h in three different effector to target (E:T) ratios. As shown in **Fig. 4e**, NK cell-mediated cytotoxicity was increased in an E:T ratio dependent manner in A-673 and MHH-ES-1, while ES7 exhibited relatively high resistance to NK cell-mediated cytotoxicity evidenced by its lower cytotoxicity even with a higher E:T ratio (3:1). In line with our hypothesis, luvixasertib pretreatment strongly enhanced NK cell-mediated cytotoxicity, which was accompanied by elevated interferon-γ levels, indicating functional activation of NK-92 cells (**Fig. 4f**). Importantly, despite the high resistance to NK cell-mediated cytotoxicity in ES7, luvixasertib enhanced the NK cell cytotoxicity to the levels similar to those observed in A-673 and MHH-ES-1 (**Fig. 4e**), further supporting the potential of TTK inhibition to reactivate NK cell killing capability.

Collectively, targeting TTK not only reduces tumor growth but also enhances NK cell-mediated cytotoxicity potentially by inducing innate immunity stimulatory phenotypes including NK ligand upregulation in EwS. Further confirmational studies are necessary to confirm whether this observation will be also reproducible using primary NK cells.

## DISCUSSION

EwS is a clinically very aggressive malignancy with a high risk for metastasis and recurrence, necessitating interdisciplinary therapeutic approaches. However, current multimodal therapies consisting of surgery, multiagent chemotherapy and radiotherapy still present several limitations including the lack of efficacy especially in relapsed and metastatic cases as well as short- and long-term sequelae including secondary malignancies. In search for more effective therapies, immunotherapeutic approaches have been clinically investigated in EwS, but unfortunately have not shown expected positive results so far. EwS has been shown to be immunologically silent and immune effector cells are physically excluded and functionally impaired in the TME. Therefore, for successful immunotherapies, the combination of two therapeutic strategies – direct reduction of tumor mass and simultaneous (re)activation of antitumor immune responses – are desirable^21,46,52^.

In this study, we demonstrate that 1) TTK overexpression is significantly associated with worse patient survival in EwS, which was confirmed with an independent cohort at the protein level; 2) TTK is a novel druggable target which can be directly and selectively inhibited with the clinical-grade drug, luvixasertib; 3) targeting TTK not only reduces EwS growth but also induces phenotypes stimulating innate immune responses and sensitizes EwS cells to NK cell-mediated cytotoxicity. Thus, TTK targeted therapy may fulfill the therapeutic strategies described above and have therapeutic potential as an independent and/or supportive therapy for other immunotherapies.

The negative prognostic role of TTK has been reported in several tumor entities such as breast^53^, colon^54^, endometrial^55^, liver cancer^46,56^, neuroblastoma^57^, renal clear cell carcinoma^58^, glioblastoma^43,59^, and multiple myeloma^60^, indicating TTK overexpression can contribute to an aggressive phenotype. However, most of these studies focused on the *TTK* mRNA level and were limited to one patient cohort in most cases^43,46,53–56,58–60^. Using two independent EwS patient cohorts, we demonstrated that TTK overexpression is significantly associated with worse patient survival at both the mRNA and protein level (**Fig. 1**), warranting further prospective studies to consolidate the prognostic value of TTK in EwS.

Cell cycle checkpoints including the G1, G2 and mitotic checkpoint are essential cellular machinery to secure genomic stability^61^. While antimitotic agents, such as vinca alkaloids and taxanes, activate the mitotic checkpoint to inhibit mitosis^62^, TTK inhibition presents a unique mechanism of action, so-called mitotic slippage, by inactivating the mitotic checkpoint, which has been shown to cause mitotic catastrophe^57,63,64^. Among several TTK inhibitors, luvixasertib (CFI-402257) is currently clinically investigated in a phase II trial in conjunction with a liquid-biopsy in patients with CDK4/6-inhibitor resistant metastatic breast cancer (NCT05601440) and has been recently granted fast track designation by the FDA. Because TTK overexpression is correlated with worse patient survival in EwS, it is important to test whether TTK expression levels could predict therapy response to TTK targeted therapy in future clinical studies^65^.

The remarkable finding of this study is that TTK inhibition exhibits innate immunity stimulatory phenotypes in EwS cells and sensitizes EwS to NK cell-mediated cytotoxicity even in the intrinsically NK-92 resistant EwS cell line, ES7, (**Fig. 4e**) by functionally activating NK-92 cells (**Fig. 4f**). Although we confirmed that luvixasertib upregulates the major NK cell receptor ligands MICA/MICB at the mRNA and protein level (**Fig. 4d**), it remains unclear whether other NK cell receptor ligands and secretory factors associated with innate immune responses (**Fig. 4a**) are involved in the enhanced NK cell cytotoxicity and should be addressed in future studies.

There are several limitations in our study: 1) Our in vivo experiment was conducted with immune compromised NSG mice, in which no functional immune effector cells including B cells, T cells and NK cells are present. Thus, we were not able to assess whether genetic and pharmacological TTK inhibition may recruit immune effector cells and enhance antitumor efficacy by activating antitumor immunity in EwS. Although there are currently no syngenic mouse models available for EwS, this point should be addressed to carefully assess the potential of TTK targeted therapy in future studies. 2) Enhanced NK cell-mediated cytotoxicity was assessed only with the human NK cell line NK-92, which was established from non-Hodgkin NK cell lymphoblastic lymphoma^66^, and not with primary NK cells. Because the inhibitory receptor repertoire of NK-92 is limited^67^, it is important to examine whether the enhanced cytotoxicity observed with NK-92 can be validated by primary NK cells with physiological inhibitory receptor repertoires.

In conclusion, we identified TTK as a novel therapeutic target which is targetable by the specific inhibitor luvixasertib (CFI-402257). Since TTK overexpression is associated with worse patient survival in EwS, TTK expression levels may serve as a selection marker for TTK targeted therapy. Our findings that TTK inhibition induces phenotypes associated with innate immune responses and enhances NK cell-mediated cytotoxicity may offer a new therapeutic strategy to reactivate antitumor immune responses in otherwise immunologically silent tumors.

## DECLARATIONS

### Ethics approval and consent to participate

Animal experiments were approved by the local government of Upper Bavaria and North Baden and performed in accordance with ARRIVE guidelines, recommendations of the European Community (86/609/EEC), and United Kingdom Coordinating Committee on Cancer Research (UKCCCR) guidelines for the welfare and use of animals in cancer research.

### Competing interests

The authors declare no conflict of interest.

### Funding

This work was mainly supported by a grant from the Deutsche Forschungsgemeinschaft (DFG-391665916 to S.O.). The laboratory of T.G.P.G. is further supported by grants from the Hector foundations (M 2410), the Monika Kutzner foundation, the Matthias-Lackas foundation, the Dr. Leopold und Carmen Ellinger foundation, the Deutsche Forschungsgemeinschaft (DFG-458891500), the German Cancer Aid (DKH-7011411, DKH-70114278, DKH-70115315, DKH-70115914), the SMARCB1 association, the Ministry of Education and Research (BMBF; SMART-CARE and HEROES-AYA), the KiKa foundation (#486), the Fight Kids Cancer foundation (FKC-NEWtargets), the KiTZ-Foundation in memory of Kirstin Diehl, the KiTZ-PMC twinning program, the German Cancer Consortium (DKTK, PRedictAHR), and the Barbara and Wilfried Mohr foundation. The laboratory of T.G.P.G. is co-funded by the European Union (ERC, CANCER-HARAKIRI, 101122595). The views and opinions expressed are, however, those of the authors only and do not necessarily reflect those of the European Union or the European Research Council. Neither the European Union nor the granting authority can be held responsible for them. E.V. was supported by the Dr. Rolf M. Schwiete foundation (2021-007), the German Academic Scholarship Foundation, the Rudolf and Brigitte Zenner foundation, and the Heinrich F. C. Behr foundation. M.B. was supported by the Fulbright Program. A.C. was funded by the German Research Foundation: CRC 1709 (B06 to A.C.) and RTG2727 – 445549683 (to A.C.) and ExU 6.1.11 (to A.C). UD was supported by the German Cancer AID (DKH-70113417, 70112018), the German Cancer Consortium (DKTK, PRedictAHR and PerVision), the Ministry of Education and Research, Technology and Space (BMBFTR-01KD2207A).

### Authors’ contributions

S.O. and T.G.P.G. conceived the study, wrote the manuscript and designed the figures and tables. S.O., M.M., A.T., A.J., E.H., J.L., M.B., E.V., A.K.C. and M.J.C.G performed in vitro experiments. S.O. performed in vivo experiments. S.O. and H.M. performed bioinformatic and statistical analyses. F.S. and R.S. provided Dox-inducible senescence model (DKFZ-BT66) and supported experimental procedures. U.D. provided patient-derived mesenchymal stem cells and helped establishing culture conditions. E.B., C.S. and A.C. contributed to writing and reviewing the manuscript and provided technical assistance. F.B. provided laboratory infra-structure and histological guidance. All authors read and approved the final manuscript.

## ACKNOWLEDGMENTS

We are grateful to S. Stein, F. Zahnow and N. Gmelin for experimental assistance. We thank A. Heier, A. Sendelhofert and C. Schmidt for technical assistance in establishing immunohistochemical staining procedures. We appreciate technical support from the Light Microscopy Core Facility and the Flow Cytometry Core Facility of the DKFZ. Our sincere thanks go to Prof. T. Milde for his helpful scientific advice.

## MATERIAL AND METHODS

### Provenience of cell lines and culture conditions

The human Ewing sarcoma (EwS) cell line A-673 and human HEK293T cells were purchased from the American Type Culture Collection (ATCC). The human EwS cell lines MHH-ES-1, SK-ES-1 and SK-N-MC, human osteosarcoma (OS) cell lines SaOS-2 and U2OS, and human natural killer (NK) cell line NK-92 were purchased from the German Collection of Microorganisms and Cell Cultures (DSMZ). The human EwS cell lines TC-32 and TC-71 were kindly provided by the Children’s Oncology Group (COG). The human EwS cell lines ES7, EW-7 and EW-22 were kindly provided by Dr. O. Delattre (Institute Curie, Paris). The human mesenchymal stem cells MSC-52 and MSC-72 originated from tumor-free bone marrow of EwS patients were kindly provided by U. Dirksen (Essen, Germany). All EwS and OS cell lines were maintained in RPMI-1640 media with stable glutamine (Biochrom, Germany) supplemented with 10% tetracycline-free fetal bovine serum (Sigma-Aldrich, Germany), 100 U/mL penicillin and 100 µg/mL streptomycin (Merck, Germany) in a humidified incubator with 5% CO_2_ at 37°C.

The human pilocytic astrocytoma cell line DKFZ-BT66, which harbors doxycycline-inducible Simian Vacuolating Virus 40 large T antigen (SV40-Tag) to suppress oncogene-induced senescence (OIS)^68^, was cultured in ABM basal media (LONZA; CC-3187, USA) supplemented with AGM SingleQuot Kit Supplements & Growth Factors (LONZA; CC-4123, USA) in the presence of 1 μg/mL doxycycline (Dox), which allows DKFZ-BT66 to proliferate, in a humidified incubator with 5% CO_2_ at 37°C. The human NK cell line NK-92 was maintained in RPMI-1640 media with stable glutamine supplemented with 20% heat-inactivated fetal bovine serum, 100 U/mL penicillin and 100 µg/mL streptomycin, 2 mM L-glutamine (Thermo Fisher Scientific, USA), 10 mM HEPES buffer (Gibco, Thermo Fisher Scientific, USA) and 10 ng/mL human interleukin-2 (IL-2) (PeproTech, USA) in a humidified incubator with 5% CO_2_ at 37°C.

MSC-52 and MSC-72 were maintained in Alpha MEM (Biochrom, Germany) supplemented with 10% tetracycline-free fetal bovine serum, 100 U/mL penicillin and 100 µg/mL streptomycin, 1% L-glutamine (Thermo Fisher Scientific) and 2 ng/mL recombinant human FGF-Basic (Thermo Fisher Scientific) in a humidified incubator with 5% CO_2_ at 37°C. All cell lines were regularly tested for the absence of mycoplasma contamination by nested-PCR. STR-profiling was regularly performed to confirm cellular identity.

### Chemical compounds

Luvixasertib (CFI-402257) was purchased from MedChemExpress. Dimethyl sulfoxide (DMSO) and MPS-1-IN-3 were purchased from Sigma-Aldrich. Compounds were resolved in DMSO and stored at –80°C. Doxycycline hyclate (for in vitro use) was purchased from Thermo Fisher Scientific. Alfa Aesar. Beladox (Dox for in vivo use) was purchased from bela-pharm. Puromycin solution was purchased from InvivoGen.

### Assessment of mRNA expression with reverse transcription quantitative polymerase chain reaction (RT-qPCR)

Total RNA was isolated using NucleoSpin RNA kit according to the manufacturer’s instruction (Macherey-Nagel, Germany). One µg of total RNA was reverse-transcribed with High-Capacity cDNA Reverse Transcription Kit (Applied Biosystems, USA). cDNA was diluted at 1:10 in double-distilled water and stored at −20°C. For RT-qPCR, 6.75 µL cDNA was mixed with 7.5 µL SYBR green Master Mix (Applied Biosystems), 0.75 µL forward and reverse primer (10 µM) in a total volume of 15 µL. RT-qPCR reactions were performed with a BioRad CFX Connect instrument using thermal cycles; heat activation at 95°C for 2 min, denaturation at 95°C for 10 sec, annealing and elongation at 60°C for 20 sec (50 cycles), final denaturation at 95°C for 30 sec. Data was analyzed by BioRad CFX Manager 3.1 software. mRNA expression levels were assessed by the 2^−ΔΔCt^ method^69^ normalized to the housekeeping gene RPLP0. Oligonucleotides were synthesized by Sigma-Aldrich. Sequences for the oligonucleotides used in this study are listed in **Suppl. Table 6**.

### Doxycycline (Dox)-inducible gene silencing by RNA interference with short hairpin RNA (shRNA)

The Tet-pLKO-puro all-in-one vector (RRID: Addgene_21915) harboring a puromycin resistance cassette and a tet-responsive element for shRNA expression was established using a publicly available protocol^70^ with In-Fusion HD Cloning Kit (Clontech). Plasmids were amplified in Stellar Competent Cells (Clontech) and shRNA integration was verified by Sanger sequencing (**Suppl. Table 6**). For lentiviral production, HEK293T cells were transfected with packaging plasmids pCMV-dR8.91 or psPAX2 (RRID: Addgene_12260), envelope plasmid pMD2.G (VSV-G) (RRID: Addgene_12259) and Tet-pLKO-puro all-in-one vectors inserted with an shRNA against TTK (shTTK_1 or shTTK_2) or a non-targeting control shRNA (shControl) (**Suppl. Table 6**) using lipofectamine LTX (Thermo Fisher Scientific). Supernatants were collected and filtered with a 0.45 µm filter to remove cell debris and lentiviral particles were added to culture media in EwS cells (A-673, ES7, and TC-71), followed by resistant cell selection with 1 µg/mL puromycin. Puromycin-selected cells were subjected to single cell cloning and those with high gene silencing efficiency (around 30% residual target gene expression after gene silencing) were selected for further analyses. Silencing induction was achieved by adding 0.1 µg/mL Dox in cell culture media every 48 h. Newly established cell lines were designated as cell line/TR/shTTK_1, cell line/TR/shTTK_2, cell line/TR/shControl.

### Proliferation assays

Depending on cell lines, 1–3×10^4^ cells/well were seeded in a 6-well plate in technical triplicate. 0.1 µg/mL Dox was added to media every 48 h to induce shRNA against TTK or non-targeting shRNA. Cells were harvested by trypsinization including cells in supernatants, and vital and dead cells were counted with a cell counter instrument (Countess™ II Automated Cell Counter, Invitrogen, Thermo Fisher Scientific) using trypan-blue (Sigma-Aldrich) exclusion.

### Clonogenic growth assays

EwS cells were seeded at a density of 0.5–5×10^3^/well in 6-well plates in technical triplicate and grown for 9–11 d, depending on cell lines. To induce shRNA against TTK or non-targeting control shRNA, Dox was added at a final concentration of 0.1 µg/mL to media every 48 h. For pharmacological TTK inhibition, EwS cells were treated with either drugs in indicated doses or equimolar vehicle (DMSO). Media were changed and drugs were renewed every 72 h. Colonies were stained with crystal violet solution (Sigma-Aldrich). The colony area and intensity were calculated with the ImageJ Plugin Colony area^71^.

### Cell viability assays and dose response analysis

Depending on cell lines, 1.5–5×10^3^ cells/well were seeded in 96-well plates and incubated for 3 h at 37°C to allow cells attach on the plate bottom. Compounds were serially diluted, and cells were incubated with compounds for 84 h at 37°C in technical triplicate. To asses cell viability, cells were incubated with resazurin (16 µg/mL, Sigma-Aldrich) for 3–5h and resorufin signals were measured using a microplate reader GloMax Discovery (Promega, USA) with an excitation wavelength of 520 nm and an emission wavelength of 580 nm. Dose response curves were simulated by nonlinear regression models and IC_50_ values were calculated using PRISM 9 (GraphPad Software Inc., USA) by normalizing to the respective controls (vehicle alone).

### Detection of senescence-associated β-galactosidase

EwS cells were seeded at a density of 15–50×10^3^/well depending on cell lines in 6-well plates and treated with 100 nM luvixasertib for 72 h. β-galactosidase was detected with senescence detection kit (Canvax, Spain) according to the manufacturer’s instruction and images were obtained using a microscopy ZEISS Cell Observer widefield microscope (Carl Zeiss Microscopy, Germany). Senescence phenotype in DKFZ-BT66 cells was induced by Dox withdrawal and served as a positive control for the induction of senescence-associated β-galactosidase.

### Coculture with human NK cell line NK-92 cells

EwS cells were pretreated with either vehicle (DMSO) or 100 nM luvixasertib for 72 h. After harvesting EwS cells by trypsinization, EwS cells were seeded in 12-well plates at a density of 150×10^3^/well and incubated for 3 h at 37°C to allow cells attach on the plate bottom. EwS cells were further incubated with or without NK-92 cells in NK cell media with indicated effector to target (E:T) ratio (1:3, 1:1 and 3:1) for 24 h. NK-92 cells were removed by gentle washing with PBS and EwS cell viability was assessed by resazurin cell viability assays as described above. To calculate cytotoxicity, EwS cell viability was normalized to each control cells (e.g., viability of EwS cells pretreated with luvixasertib and cocultured with NK cells was normalized to that of cells pretreated with luvixasertib without NK cell coculture).

### Interferon-γ (IFN-γ) measurement

EwS cells were pretreated either vehicle (DMSO) or 100 nM luvixasertib for 72 h. After harvesting EwS cells by trypsinization, EwS cells were seeded in 96-well white plates at a density of 12×10^3^/well in technical duplicate and incubated for 3 h at 37°C to allow cells attach on the plate bottom. EwS cells were further incubated with or without NK-92 cells in NK cell media with 1:3 (A-673) and 3:1 (ES7) for 24 h. IFN-γ levels were assessed using Lumit Human IFN-γ Immunoassay (Promega) according to the manufacturer’s instruction and luminescence signals were measured with a microplate reader GloMax Discovery.

### Detection of NK receptor ligands by flow cytometry

EwS cells were pretreated either vehicle (DMSO) or 100 nM luvixasertib for 72 h and harvested by Accutase (Thermo Fisher Scientific). Cells were washed once with staining buffer (2% FCS in PBS) and incubated with phycoerythrin (PE)-conjugated anti human MICA/MICB antibody (BioLegend, USA) in a dilution of 1:100 on ice for 30 min in the dark. Unstained and cells incubated with isotype antibody (mouse monoclonal IgG2a, κ, BioLegend) served as negative controls. Cells were centrifuged, washed once with staining buffer and resuspended in staining buffer containing DAPI (0.2 mg/mL final concentration). Samples were acquired using a flow cytometer BD FACSCanto II (BD Biosciences, USA) and data were analyzed using the FlowJo v10 software (BD Biosciences). PE signals from live single cells were detected by excluding cell debris, doublet exclusion and gating cells based on DAPI positivity. Mean fluorescent intensity of PE was analyzed and data were presented as fold change (luvixasertib vs DMSO). Antibodies used in this study are summarized in **Suppl. Table 7**.

### Transcriptome profiling and gene ontology (GO) analysis

To profile transcriptomes after TTK silencing and pharmacological TTK inhibition, A-673/TR/shTTK_1, A-673/TR/shTTK_2, A-673/TR/shControl, ES7/TR/shTTK_1, ES7/TR/shTTK_2 and ES7/TR/shControl were treated with 0.1 µg/mL Dox for 72 h (A-673) and 96 h (ES7). For pharmacological TTK inhibition, A-673 and ES7 cells were treated with either luvixasertib (IC_50_ for each cell line) or equimolar vehicle (DMSO) for 72 h. Total RNA was extracted using the NucleoSpin RNA kit according to the manufacturer’s instruction (Macherey-Nagel). mRNA samples with RNA integrity numbers (RIN) >9 were hybridized to Human Affymetrix Clariom D microarrays at IMGM Laboratories (Munich, Germany). Data were quantile-normalized with Transcriptome Analysis Console (v4.0; Thermo Fisher Scientific) using the SST-RMA algorithm^72^. Gene annotation was performed with the Affymetrix library for Clariom D Array (version 2, human). Gene expression values were log_2_ transformed and differentially expressed genes (DEGs) were defined by calculating fold changes (FCs) of gene expression normalized to shControl in case of TTK silencing and to vehicle (DMSO) in case of pharmacological TTK inhibition by luvixasertib for each cell line. For downstream analyses, genes with a minimum absolute log_2_ FC of 0.5 were included. For GO enrichment analysis under the condition of TTK silencing or pharmacological TTK inhibition in each cell line, commonly regulated genes in both cell lines and two experimental settings were extracted using Draw Venn Diagram (Van de Peer Lab, http://bioinformatics.psb.ugent.be/webtools/Venn/)^73^. The commonly regulated genes were then interrogated for overrepresentation of biological processes using GO enrichment analysis^74–76^. For TTK co-expression analysis, correlation between TTK and expression of other genes in 166 EwS tumors was estimated by calculating Pearson correlation coefficients. Those genes with |*r_Pearson_*| > 0.5 were further subjected to GO enrichment analysis. Heat maps were created by Morpheus (https://software.broadinstitute.org/Morpheus)^77^ using the Pearson correlation coefficients between TTK and its co- or inversely expressed genes described above. For patient survival analysis in terms of antiviral innate immune response signature (GO:0140374), signature scores were calculated for each clinical sample based on Gene Set Variation Analysis (GSVA) using OmicsBridge^78^ and patients were stratified by a median signature score for the antiviral innate immune response.

### Murine xenograft models

2–2.5×10^6^ EwS cells resuspended in a mix of 1:1 PBS and Geltrex Basement Membrane Mix (Thermo Fisher Scientific) were subcutaneously injected in the right flank of 10–12 weeks old NOD/Scid/gamma (NSG) mice. Tumor growth was assessed by measuring xenografted tumor size in two-dimension with a caliper every 2–3 d. The tumor volume was estimated by the formula length×(width)^2^/2. Once subcutaneous xenografts were palpable (approx. 5 mm in diameter), animals were randomized in the treatment group or control group. For *TTK* silencing 2 mg/mL Dox (BelaDox, Bela-pharm, Germany) was added in drinking water containing 5% sucrose (Sigma-Aldrich) for *ad libitum* uptake (Dox+), while the control group received sucrose alone (Dox–). For pharmacological TTK inhibition, the treatment group received luvixasertib 8.5 mg/kg p.o., q.d. and the control group vehicle (DMSO) alone for 9 d. The primary endpoint was set at reaching xenograft diameter of 1.5 cm, where animals were sacrificed by cervical dislocation. Other criteria for defined endpoint were: weight loss of more than 20% assessed by the highest weight monitored during the experiment, abnormal behavior, sign of diarrhea, reduced activity. Animals were excluded in case no subcutaneous xenograft growth was observed.

### Histology, immunohistochemistry (IHC), and evaluation of immunoreactivity

Formalin-fixed, paraffin-embedded (FFPE) tissue sections were routinely processed and stained with hematoxylin and eosin for histological assessment, including tissue structure, cellular morphology, mitosis, and cell death. For detection of cleaved caspase 3 (CC3), antigen retrieval was performed by heating in Target Retrieval Solution, Citrate pH 6.0 (S2369, Agilent Technologies, USA). Slides were incubated with a rabbit anti-human cleaved caspase 3 primary antibody (Cell Signaling Technology, USA) for 60 min at room temperature, followed by detection with ImmPRESS Reagent Kit (Vector Laboratories, USA). Staining was developed using DAB + (Agilent Technologies) as a chromogen, and slides were counterstained with Gill’s hematoxylin (Vector Laboratories). For detection of TTK, antigen retrieval was performed by heating in citrate buffer pH 6.0 for 20 min. Slides were incubated with a mouse monoclonal anti-human TTK primary antibody (1:50) for 2 hours at 37°C, followed by detection with Dako REAL Detection System, Alkaline Phosphatase/RED Rabbit/Mouse (Agilent Dako, Denmark) according to the manufacturer’s instruction. Slides were counterstained with Mayer’s hemalum (Carl Roth, Germany). Slides were scanned with a NanoZoomer-SQ digital slide scanner (Hamamatsu Photonics K.K., Japan). Mitotic and CC3-positive cells were quantified by assessing ten high-power fields under the microscope. Antibodies used in this study are summarized in **Suppl. Table 7**.

### Statistical analyses

Statistical data analyses were performed using PRISM 10 (GraphPad Software Inc., USA). Hypothesis tests for two groups were performed with a two-sided Mann-Whitney U test, if not otherwise specified in figure legends. For bivariate correlations, Pearson correlation coefficients were calculated and hypothesis tests for a lineal relationship were performed with PRISM 10. Data are presented as scatter-bar-plots with horizontal bars indicating means and whiskers the standard error of the mean (SEM), if not otherwise specified in figure legends. The sample size for in vitro experiments was chosen empirically. The sample size for in vivo experiments was predetermined using power calculations with *β* = 0.8 and *α* <0.05 based on preliminary data and in compliance with the 3R system (replacement, reduction, refinement). For survival analysis, overall survival using clinical data was presented by Kaplan-Meier curves, and survival functions between groups defined in figure legends were analyzed by a log-rank test or a Mantel-Haenszel test with PRISM 10. *P*-values < 0.05 were considered as statistically significant. *P*-values were analyzed by two-sided statistical tests, if not otherwise specified in figure legends.

---

**Supplementary Fig. 1.**
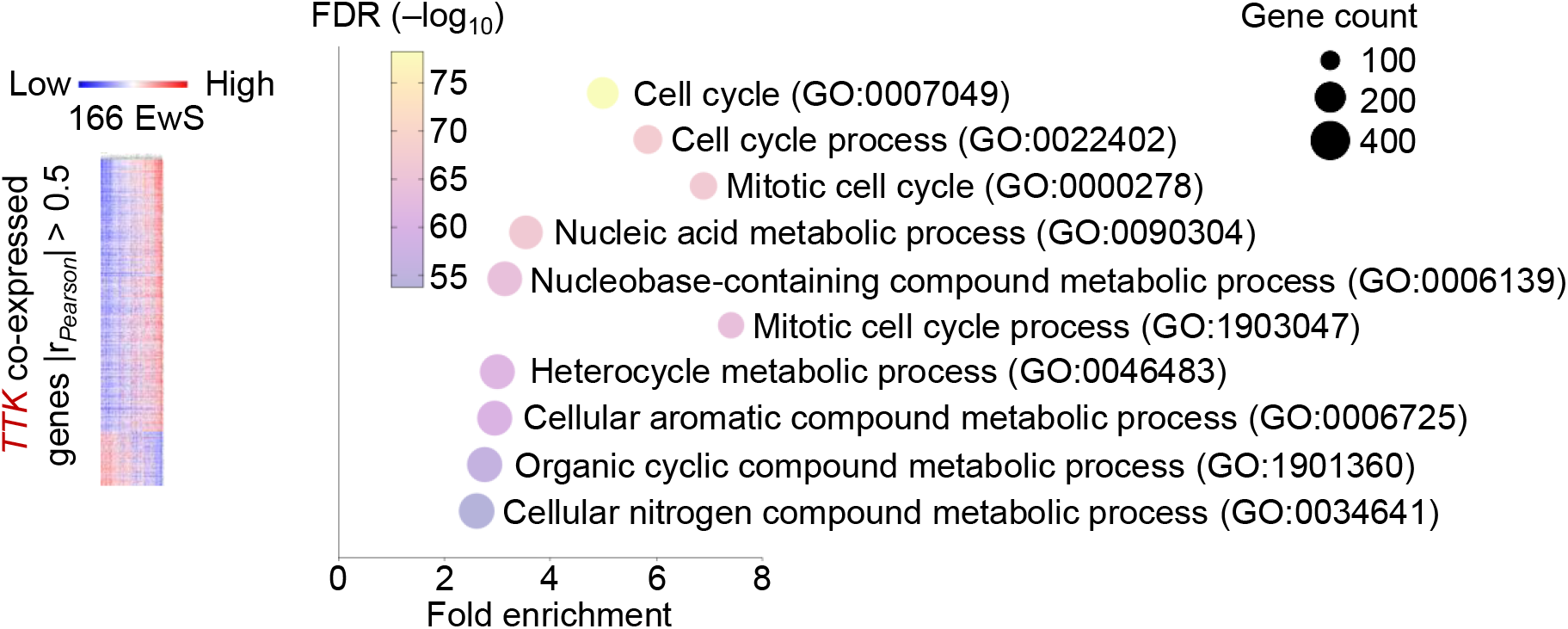
*TTK* co-expressed genes are functionally associated with mitotic cell proliferation in EwS tumors. *TTK* co-expressed genes were identified by calculating Pearson correlation coefficients for each gene in 166 EwS tumor samples and displayed with heatmap (left). Gene Ontology (GO) enrichment analysis displayed as a bubble plot of overrepresented GO using biological process (BP) for *TTK* co-expressed genes. Top 10 significant BPs are shown (right).

**Supplementary Fig. 2.**
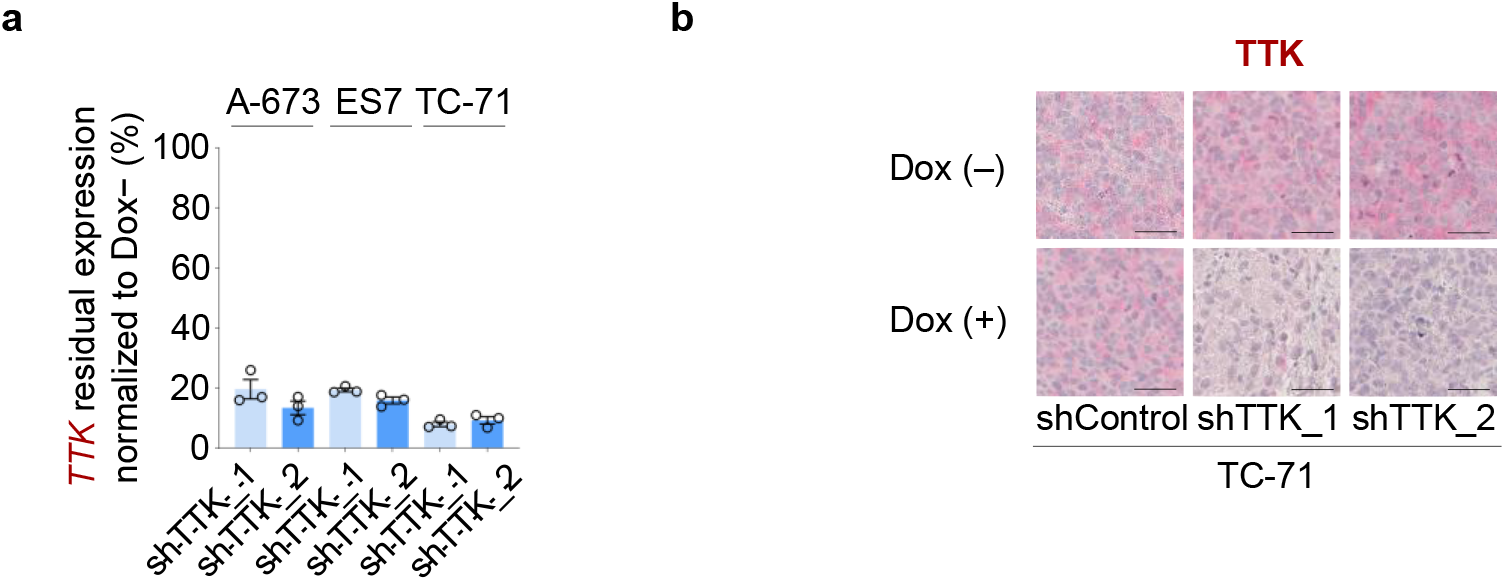
Validation of TTK silencing in vitro and in vivo. **a)** *TTK* expression analysis in three EwS cell lines (A-673, ES7 and TC-71) 48 h after *TTK* silencing. Residual TTK expression levels were calculated by normalizing to the control (without *TTK* silencing). Horizontal bars indicate means and whiskers indicate the SEM. *n*=3 biologically independent experiments. **b)** Immunohistochemical analyses for TTK silencing confirmation in TC-71 xenografts. Scale bar=50 µm

**Supplementary Fig. 3.**
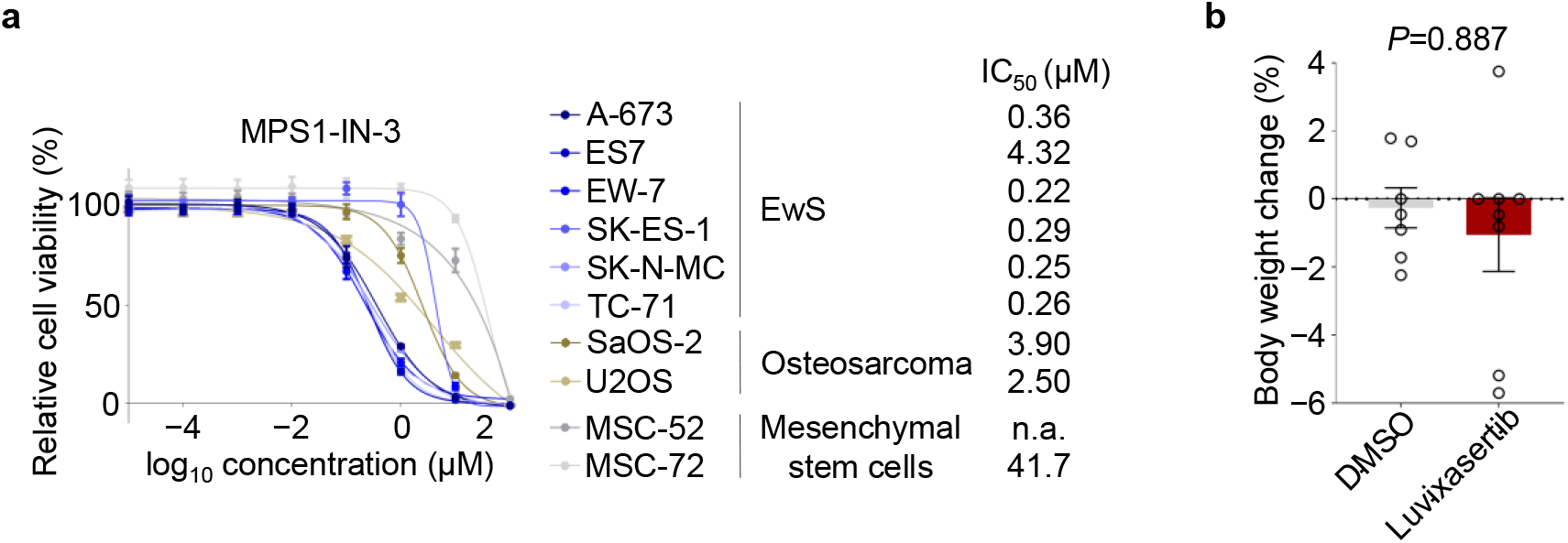
Dose response analysis of MPS1-IN-3 and toxicity assessment of luvixasertib by mouse body weight. **a)** Dose response analysis of MPS-1-IN-3 in six EwS cell lines (A-673, ES7, EW-7, SK-ES-1, SK-N-MC and TC-71), two osteosarcoma cell lines (SaOS-2 and U2OS), and patient-derived mesenchymal stem cells (MSC-52 and MSC-72). IC_50_ values were estimated with a non-linear regression curve fit method. *n*=3 biologically independent experiments. **b)** Toxicity assessment of luvixasertib by animal body weight at the treatment end.

**Supplementary Fig. 4.**
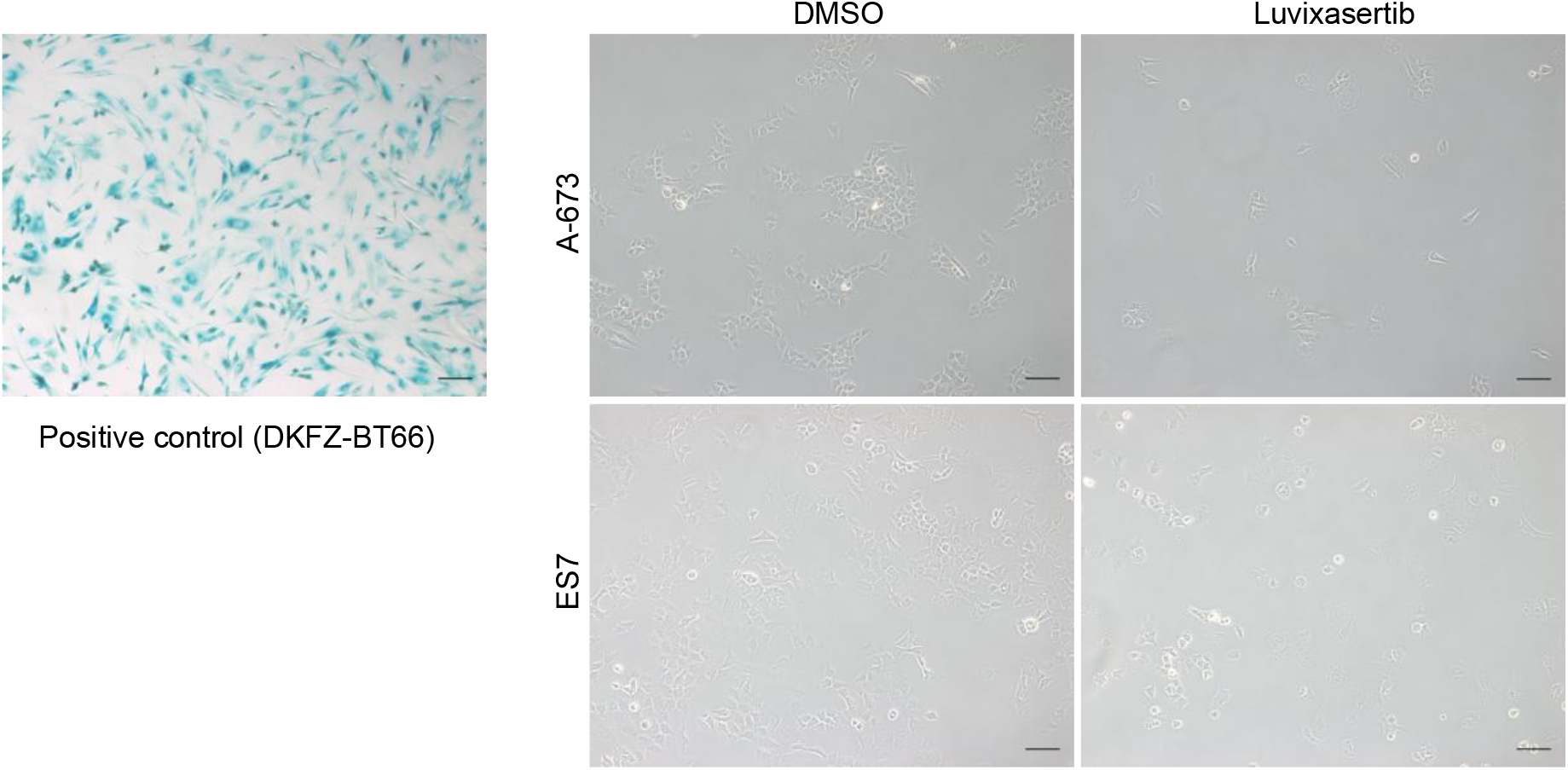
Senescence induction assessment by detecting senescence-associated β-galactosidase. Detection of senescence-associated β-galactosidase in two EwS cell lines (A-673 and ES7) treated with either vehicle (DMSO) or luvixasertib. DKFZ-BT66, an inducible senescence model, serves as a positive control. Scale bar=100 µm.

## Notes

### Competing Interest Statement

The authors have declared no competing interest.

## REFERENCES

1. Grünewald, T.G.P. et al. Ewing sarcoma. Nat Rev Dis Primers 4, 5 (2018).

2. Delattre, O. et al. Gene fusion with an ETS DNA-binding domain caused by chromosome translocation in human tumours. Nature 359, 162–5 (1992).

3. Sorensen, P.H. et al. A second Ewing’s sarcoma translocation, t(21;22), fuses the EWS gene to another ETS-family transcription factor, ERG. Nat Genet 6, 146–51 (1994).

4. Crompton, B.D. et al. The genomic landscape of pediatric Ewing sarcoma. Cancer Discov 4, 1326–41 (2014).

5. Riggi, N. et al. EWS-FLI1 utilizes divergent chromatin remodeling mechanisms to directly activate or repress enhancer elements in Ewing sarcoma. Cancer Cell 26, 668–681 (2014).

6. Saulnier, O. et al. ERG transcription factors have a splicing regulatory function involving RBFOX2 that is altered in the EWS-FLI1 oncogenic fusion. Nucleic Acids Res 49, 5038–5056 (2021).

7. Zollner, S.K. et al. Ewing Sarcoma-Diagnosis, Treatment, Clinical Challenges and Future Perspectives. J Clin Med 10(2021).

8. Schep-Wijnveen, H.J.M. et al. Increased Incidence and Improved Survival of Ewing and Ewing-Like Sarcomas in Children and Young Adolescents in the Netherlands Since the 1990s: A Population-Based Study. Cancer Med 15(2026).

9. Valentin, T. et al. Long-Term Analysis of Patients With Ewing Sarcoma Included in the Euro-EWING99 Study. J Clin Oncol, JCO2502516 (2026).

10. Ginsberg, J.P. et al. Long-term survivors of childhood Ewing sarcoma: report from the childhood cancer survivor study. J Natl Cancer Inst 102, 1272–83 (2010).

11. Ramsey, D.C. et al. Long-term outcomes of evolving treatment regimens in Ewing sarcoma survivors diagnosed 1970-1999: A report from the Childhood Cancer Survivor Study. Cancer 132, e70504 (2026).

12. Sanford, N.N. et al. Characteristics and Predictors for Secondary Leukemia and Myelodysplastic Syndrome in Ewing and Osteosarcoma Survivors. Int J Radiat Oncol Biol Phys 103, 52–61 (2019).

13. Yu, A.L. et al. Anti-GD2 antibody with GM-CSF, interleukin-2, and isotretinoin for neuroblastoma. N Engl J Med 363, 1324–34 (2010).

14. Paruzzo, L. et al. Decade-long persistence of CD19 CAR T cells in B cell lymphomas. Nat Med 32, 3276–3287 (2026).

15. Barnett, K.K. et al. FDA Approval Summary: Afamitresgene Autoleucel for Adults with HLA-Restricted, MAGE-A4-Positive Unresectable or Metastatic Synovial Sarcoma after Prior Chemotherapy. Clin Cancer Res 31, 3112–3117 (2025).

16. Juan Ribelles, A., et al. Recurrent and Refractory Ewing Sarcoma Phase I/II Trials: Current Perspective From the Euro-Ewing Consortium. JCO Precis Oncol 9, e2500377 (2025).

17. Morales, E. et al. Role of immunotherapy in Ewing sarcoma. J Immunother Cancer 8(2020).

18. Stahl, D., Gentles, A.J., Thiele, R. & Guetgemann, I. Prognostic profiling of the immune cell microenvironment in Ewing?s Sarcoma Family of Tumors. Oncoimmunology 8(2019).

19. Visser, L.L. et al. Ewing Sarcoma Single-cell Transcriptome Analysis Reveals Functionally Impaired Antigen-presenting Cells. Cancer Res Commun 3, 2158–2169 (2023).

20. Balzasch, B.M. & Cerwenka, A. Microenvironmental signals shaping NK-cell reactivity in cancer. Eur J Immunol 53, e2250103 (2023).

21. Zitvogel, L., Galluzzi, L., Smyth, M.J. & Kroemer, G. Mechanism of action of conventional and targeted anticancer therapies: reinstating immunosurveillance. Immunity 39, 74–88 (2013).

22. Mills, G.B. et al. Expression of TTK, a novel human protein kinase, is associated with cell proliferation. J Biol Chem 267, 16000–6 (1992).

23. Stucke, V.M., Sillje, H.H., Arnaud, L. & Nigg, E.A. Human Mps1 kinase is required for the spindle assembly checkpoint but not for centrosome duplication. EMBO J 21, 1723–32 (2002).

24. Weiss, E. & Winey, M. The Saccharomyces cerevisiae spindle pole body duplication gene MPS1 is part of a mitotic checkpoint. J Cell Biol 132, 111–23 (1996).

25. Abrieu, A. et al. Mps1 is a kinetochore-associated kinase essential for the vertebrate mitotic checkpoint. Cell 106, 83–93 (2001).

26. Faesen, A.C. et al. Basis of catalytic assembly of the mitotic checkpoint complex. Nature 542, 498–502 (2017).

27. Nekhai, S., Shukla, R.R. & Kumar, A. A human primary T-lymphocyte-derived human immunodeficiency virus type 1 Tat-associated kinase phosphorylates the C-terminal domain of RNA polymerase II and induces CAK activity. J Virol 71, 7436–41 (1997).

28. Nekhai, S., Shukla, R.R., Fernandez, A., Kumar, A. & Lamb, N.J. Cell cycle-dependent stimulation of the HIV-1 promoter by Tat-associated CAK activator. Virology 266, 246–56 (2000).

29. Nekhai, S. et al. HIV-1 Tat-associated RNA polymerase C-terminal domain kinase, CDK2, phosphorylates CDK7 and stimulates Tat-mediated transcription. Biochemical Journal 364, 649–657 (2002).

30. Vleugel, M. et al. Sequential multisite phospho-regulation of KNL1-BUB3 interfaces at mitotic kinetochores. Mol Cell 57, 824–835 (2015).

31. Yamagishi, Y., Yang, C.H., Tanno, Y. & Watanabe, Y. MPS1/Mph1 phosphorylates the kinetochore protein KNL1/Spc7 to recruit SAC components. Nat Cell Biol 14, 746–52 (2012).

32. Fischer, E.S. et al. Juxtaposition of Bub1 and Cdc20 on phosphorylated Mad1 during catalytic mitotic checkpoint complex assembly. Nat Commun 13, 6381 (2022).

33. Ji, W., Luo, Y., Ahmad, E. & Liu, S.T. Direct interactions of mitotic arrest deficient 1 (MAD1) domains with each other and MAD2 conformers are required for mitotic checkpoint signaling. J Biol Chem 293, 484–496 (2018).

34. Tipton, A.R. et al. Monopolar spindle 1 (MPS1) kinase promotes production of closed MAD2 (C-MAD2) conformer and assembly of the mitotic checkpoint complex. J Biol Chem 288, 35149–58 (2013).

35. Ji, Z., Gao, H., Jia, L., Li, B. & Yu, H. A sequential multi-target Mps1 phosphorylation cascade promotes spindle checkpoint signaling. Elife 6(2017).

36. Watson, E.R., Brown, N.G., Peters, J.M., Stark, H. & Schulman, B.A. Posing the APC/C E3 Ubiquitin Ligase to Orchestrate Cell Division. Trends Cell Biol 29, 117–134 (2019).

37. Bolanos-Garcia, V.M. Mps1 kinase functions in mitotic spindle assembly and error correction. Trends Biochem Sci 50, 438–453 (2025).

38. Musacchio, A. The Molecular Biology of Spindle Assembly Checkpoint Signaling Dynamics. Curr Biol 25, R1002–18 (2015).

39. McAinsh, A.D. & Kops, G. Principles and dynamics of spindle assembly checkpoint signalling. Nat Rev Mol Cell Biol 24, 543–559 (2023).

40. Baldauf, M.C. et al. Systematic identification of cancer-specific MHC-binding peptides with RAVEN. Oncoimmunology 7, e1481558 (2018).

41. Ohmura, S. et al. Translational evidence for RRM2 as a prognostic biomarker and therapeutic target in Ewing sarcoma. Molecular Cancer 20(2021).

42. Gordon, S. et al. Proteomic landscape of Ewing sarcoma primary tumors and metastases. Nat Commun 17(2026).

43. Tannous, B.A. et al. Effects of the selective MPS1 inhibitor MPS1-IN-3 on glioblastoma sensitivity to antimitotic drugs. J Natl Cancer Inst 105, 1322–31 (2013).

44. Liu, Y. et al. Discovery of Pyrazolo[1,5-a]pyrimidine TTK Inhibitors: CFI-402257 is a Potent, Selective, Bioavailable Anticancer Agent. ACS Med Chem Lett 7, 671–5 (2016).

45. Mason, J.M. et al. Functional characterization of CFI-402257, a potent and selective Mps1/TTK kinase inhibitor, for the treatment of cancer. Proc Natl Acad Sci U S A 114, 3127–3132 (2017).

46. Chan, C.Y. et al. CFI-402257, a TTK inhibitor, effectively suppresses hepatocellular carcinoma. Proc Natl Acad Sci U S A 119, e2119514119 (2022).

47. Johmura, Y. et al. Necessary and sufficient role for a mitosis skip in senescence induction. Mol Cell 55, 73–84 (2014).

48. Colucci, M. et al. Retinoic acid receptor activation reprograms senescence response and enhances anti-tumor activity of natural killer cells. Cancer Cell 42, 646–661 e9 (2024).

49. Selt, F. et al. Establishment and application of a novel patient-derived KIAA1549:BRAF-driven pediatric pilocytic astrocytoma model for preclinical drug testing. Oncotarget 8, 11460–11479 (2017).

50. Imai, K., Matsuyama, S., Miyake, S., Suga, K. & Nakachi, K. Natural cytotoxic activity of peripheral-blood lymphocytes and cancer incidence: an 11-year follow-up study of a general population. Lancet 356, 1795–9 (2000).

51. Lopez-Soto, A., Gonzalez, S., Smyth, M.J. & Galluzzi, L. Control of Metastasis by NK Cells. Cancer Cell 32, 135–154 (2017).

52. Kitajima, S. et al. MPS1 inhibition primes immunogenicity of KRAS-LKB1 mutant lung cancer. Cancer Cell 40, 1128–1144 e8 (2022).

53. Gyorffy, B. et al. TP53 mutation-correlated genes predict the risk of tumor relapse and identify MPS1 as a potential therapeutic kinase in TP53-mutated breast cancers. Mol Oncol 8, 508–19 (2014).

54. Zhang, L. et al. Mitotic checkpoint kinase Mps1/TTK predicts prognosis of colon cancer patients and regulates tumor proliferation and differentiation via PKCalpha/ERK1/2 and PI3K/Akt pathway. Med Oncol 37, 5 (2019).

55. Du, H. et al. Upregulation of TTK expression is associated with poor prognosis and immune infiltration in endometrial cancer patients. Cancer Cell Int 24, 20 (2024).

56. Liu, X., Liao, W., Yuan, Q., Ou, Y. & Huang, J. TTK activates Akt and promotes proliferation and migration of hepatocellular carcinoma cells. Oncotarget 6, 34309–20 (2015).

57. Simon Serrano, S., et al. Inhibition of mitotic kinase Mps1 promotes cell death in neuroblastoma. Sci Rep 10, 11997 (2020).

58. Singh, A. & Lakkaniga, N.R. TTK Overexpression as a Prognostic Indicator and Immune Modulator in Kidney Renal Clear Cell Carcinoma. Mol Carcinog 65, 989–1005 (2026).

59. Maachani, U.B. et al. Targeting MPS1 Enhances Radiosensitization of Human Glioblastoma by Modulating DNA Repair Proteins. Mol Cancer Res 13, 852–62 (2015).

60. Longo, L.V.G. et al. TTK/MPS1 inhibitor OSU-13 targets the mitotic checkpoint and is a potential therapeutic strategy for myeloma. Haematologica 109, 578–590 (2024).

61. Matthews, H.K., Bertoli, C. & de Bruin, R.A.M. Cell cycle control in cancer. Nat Rev Mol Cell Biol 23, 74–88 (2022).

62. Weaver, B.A.A. & Cleveland, D.W. Decoding the links between mitosis, cancer, and chemotherapy: The mitotic checkpoint, adaptation, and cell death. Cancer Cell 8, 7–12 (2005).

63. Soria-Bretones, I. et al. The spindle assembly checkpoint is a therapeutic vulnerability of CDK4/6 inhibitor-resistant ER(+) breast cancer with mitotic aberrations. Sci Adv 8, eabq4293 (2022).

64. Tardif, K.D. et al. Characterization of the cellular and antitumor effects of MPI-0479605, a small-molecule inhibitor of the mitotic kinase Mps1. Mol Cancer Ther 10, 2267–75 (2011).

65. Zaman, G.J.R. et al. TTK Inhibitors as a Targeted Therapy for CTNNB1 (beta-catenin) Mutant Cancers. Mol Cancer Ther 16, 2609–2617 (2017).

66. Gong, J.H., Maki, G. & Klingemann, H.G. Characterization of a human cell line (NK-92) with phenotypical and functional characteristics of activated natural killer cells. Leukemia 8, 652–8 (1994).

67. Maki, G., Klingemann, H.G., Martinson, J.A. & Tam, Y.K. Factors regulating the cytotoxic activity of the human natural killer cell line, NK-92. J Hematother Stem Cell Res 10, 369–83 (2001).

68. Selt, F. et al. Dkfz-Bt66-a Novel Pilocytic Astrocytoma Model for Preclinical Drug Testing. Neuro-Oncology 18, 84–84 (2016).

69. Livak, K.J. & Schmittgen, T.D. Analysis of relative gene expression data using real-time quantitative PCR and the 2(-Delta Delta C(T)) Method. Methods 25, 402–8 (2001).

70. Wiederschain, D. et al. Single-vector inducible lentiviral RNAi system for oncology target validation. Cell Cycle 8, 498–504 (2009).

71. Guzmán, C., Bagga, M., Kaur, A., Westermarck, J. & Abankwa, D. ColonyArea: an ImageJ plugin to automatically quantify colony formation in clonogenic assays. PLoS One 9, e92444 (2014).

72. Machiela, M.J. et al. Genome-wide association study identifies multiple new loci associated with Ewing sarcoma susceptibility. Nat Commun 9, 3184 (2018).

73. Lab, V.d.P. Draw Venn Diagram Vol. 2020.

74. The Gene Ontology resource: enriching a GOld mine. Nucleic Acids Res 49, D325–d334 (2021).

75. Ashburner, M. et al. Gene ontology: tool for the unification of biology. The Gene Ontology Consortium. Nat Genet 25, 25–9 (2000).

76. Mi, H., Muruganujan, A., Ebert, D., Huang, X. & Thomas, P.D. PANTHER version 14: more genomes, a new PANTHER GO-slim and improvements in enrichment analysis tools. Nucleic Acids Res 47, D419–d426 (2019).

77. Institute, B. Morpheus. Vol. 2021.

78. Matsuo, H., Mahmoud, M.A.A., Hu, Z., Battioni, C.B. & Sun, C. OmicsBridge: A Shiny-based Interface for Bridging Omics Datasets and Exploring Clinical Relevance. Bioinformatics Advances (2026).

